# Impaired skeletal mechanoadaptation in *Wnt1*^G177C^ mutant mice is associated with altered *Nr4a2* expression

**DOI:** 10.64898/2026.12.15.774157

**Authors:** Mubashir Ahmad, Christoph Kölbl, Humma Sarwar, Melanie Haffner-Luntzer, Verena Fischer, Amelie Eckert, Sandra Nungeß, Astrid Schoppa, Timur Alexander Yorgan, Michael Amling, Thorsten Schinke, Anita Ignatius

**Affiliations:** Institute of Orthopedic Research and Biomechanics, Ulm University Medical Center, Ulm, Germany; Department of Osteology and Biomechanics, University Medical Center Hamburg-Eppendorf, Hamburg, Germany

**Author notes:** **Correspondence:** Anita Ignatius, Mubashir Ahmad.

**Keywords:** Wnt1, Nr4a2, osteogenesis imperfecta, mechanical loading, osteoblast differentiation

## Abstract

Mechanical loading is essential for maintaining skeletal integrity, and Wnt1 is a key osteoanabolic ligand involved in skeletal mechanotransduction. Pathogenic variants in *Wnt1* are associated with early-onset osteoporosis and osteogenesis imperfecta. However, how these variants affect skeletal mechanoadaptation remains poorly understood. Here, we investigated the effects of the *Wnt1*^G177C^ mutation on skeletal responses to mechanical loading and sought to identify molecular regulators of *Wnt1*-associated osteoblast mechanotransduction. Wild-type (*Wnt1*^+/+^) and *Wnt1*^G177C/G177C^ mice underwent strain-calibrated cyclic axial loading of the ulna. Mechanical loading significantly increased cortical thickness in wild-type mice but not in mutant mice. Integrative transcriptomic analyses of mechanically loaded ulnae and mechanically stimulated osteoblasts following *Wnt1* silencing identified *Nr4a2* as a candidate regulator of *Wnt1*-associated mechanotransduction. Laminar fluid flow increased *Nr4a2*, *Runx2*, and *Sp7* expression in wild-type osteoblasts, whereas these responses were attenuated in mutant osteoblasts. Silencing of *Nr4a2* reduced cellular alkaline phosphatase activity and *Alpl* expression, supporting its contribution to osteoblast differentiation. Furthermore, silencing of *Wnt1* or *Ctnnb1* reduced *Nr4a2* expression, whereas *Nr4a2* silencing did not alter *Wnt1* or *Ctnnb1* expression. Combined knockdown did not further reduce cellular alkaline phosphatase activity compared with individual knockdowns, suggesting potentially overlapping regulatory mechanisms. Collectively, our findings associate the *Wnt1*^G177C^ mutation with impaired skeletal mechanoadaptation and attenuated mechanically induced osteogenic transcriptional responses. We further identify *Nr4a2* as a regulator of osteoblast differentiation and a potential downstream component of *Wnt1*-associated β-catenin signaling, providing new insights into the molecular mechanisms potentially contributing to *Wnt1*-associated skeletal fragility.

## Introduction

Bone continuously adapts its structure and mechanical properties in response to mechanical loading. This process, known as skeletal mechanoadaptation, is essential for maintaining bone mass and integrity (1, 2). Bone cells, particularly osteocytes, sense mechanical stimuli and coordinate osteoblast and osteoclast activity to regulate bone modeling and remodeling (2, 3). Several signaling pathways contribute to mechanotransduction, including mechanosensitive ion channels, prostaglandin signaling, and Wnt/β-catenin signaling (4, 5). Mechanical loading significantly regulates bone formation via the activation of Wnt/β-catenin signaling pathway, by both upregulating load-responsive Wnt ligands and suppressing negative Wnt regulators (3). Despite substantial progress in understanding these mechanisms, it remains incompletely understood how disease-associated genetic alterations affect skeletal mechanoadaptation and the underlying osteogenic transcriptional responses.

Canonical Wnt/β-catenin signaling plays a central role in skeletal development, osteoblast differentiation, and bone homeostasis. Human genetic studies have demonstrated that loss-of-function mutations in the Wnt co-receptor low-density lipoprotein receptor-related protein 5 (LRP5) cause osteoporosis-pseudoglioma syndrome, whereas activating mutations are associated with increased bone mass (6, 7). Experimental studies have further established that β-catenin regulates osteoblast lineage commitment, differentiation, and the coupling of bone formation and resorption (8–10). Among the Wnt ligands, Wnt1 has emerged as an important regulator of skeletal integrity. Pathogenic *Wnt1* variants cause early-onset osteoporosis and osteogenesis imperfecta, characterized by reduced bone mass, impaired bone quality, and increased fracture susceptibility (11, 12). *Wnt1* also contributes to osteoblast function and mechanically induced bone formation (13, 14). Consistent with these findings, mice carrying the osteogenesis imperfecta-associated *Wnt1*^G177C^ mutation exhibit reduced bone mass, impaired bone matrix quality, and increased skeletal fragility (15). These mice nevertheless retain anabolic responses to parathyroid hormone and activating Lrp5 mutations, suggesting that certain osteoanabolic mechanisms remain functional despite impaired Wnt1 function (16). However, whether the *Wnt1*^G177C^ mutation compromises skeletal adaptation to mechanical loading remains unclear.

Mechanical stimulation activates *Wnt*-associated signaling pathways and osteogenic transcriptional programs that contribute to bone formation. In our previous study, we demonstrated that laminar fluid flow (LFF) increased *Wnt1* expression in primary osteoblasts and that *Wnt1* promoted osteoblast differentiation through β-catenin-associated signaling and tissue-type plasminogen activator (encoded by *Plat*) (17). *Wnt1* depletion also attenuated mechanically induced expression of the osteogenic transcription factors runt related transcription factor 2 (*Runx2*) and Sp7 transcription factor 7 (*Sp7*) (17), highlighting its contribution to osteoblast mechanotransduction. However, the molecular regulators linking *Wnt1*-associated signaling to osteogenic transcriptional responses remain insufficiently characterized. Identifying these regulators may help clarify the mechanisms underlying impaired skeletal mechanoadaptation in *Wnt1*-associated bone disorders.

In the present study, we hypothesized that the osteogenesis imperfecta type XV-associated *Wnt1*^G177C^ mutation compromises skeletal mechanoadaptation by impairing mechanically induced osteogenic transcriptional responses. To test this hypothesis, we employed strain-calibrated cyclic axial loading of the ulna in wild-type and *Wnt1*^G177C/G177C^ mice and assessed cortical bone adaptation and loading-induced transcriptional changes. By integrating the *in vivo* transcriptomic data with our previously published RNA sequencing dataset from mechanically stimulated osteoblasts following *Wnt1* silencing (17), we identified *Nr4a2* as a candidate regulator of *Wnt1*-associated mechanotransduction. We subsequently investigated its contribution to osteoblast differentiation and its functional relationship with *Wnt1* and *β-catenin*. Through these complementary *in vivo* and *in vitro* approaches, we aimed to elucidate molecular alterations associated with impaired skeletal mechanoadaptation in *Wnt1*-associated bone disorders.

## Materials and Methods

### Animal experimentation

All animal experiments were performed in accordance with applicable guidelines for laboratory animal research and reporting, including the ARRIVE guidelines (18), and were approved by the Regierungspräsidium Tübingen, Germany (license no. 1566). Twelve-week-old female wild-type (*Wnt1*^+/+^) and homozygous mutant (*Wnt1*^G177C/G177C^) mice were maintained under specific pathogen-free conditions at Ulm University. Animals were housed under a 12 h light/dark cycle at 21 °C and 55% ± 10% relative humidity, with ad libitum access to standard chow and water.

### *Ex vivo* strain calibration and *in vivo* mechanical loading

The ulna-loading protocol was established using previously described strain-calibration procedures (19). Briefly, strain gauges were attached to the mediolateral surface of ulnae isolated from 12-week-old female *Wnt1*^+/+^ and *Wnt1*^G177C/G177C^ mice after euthanasia. The right ulna was positioned in the loading device, and the relationship between applied force and surface strain was determined to identify the force required to generate approximately 2,000 microstrain (µstrain). Because the force-strain relationship differed between genotypes, cyclic axial compression was applied at 2 Hz using peak forces of 2.0 N for *Wnt1*^+/+^ mice and 0.5 N for *Wnt1*^G177C/G177C^ mice. Under anesthesia, mice underwent cyclic axial loading of the right ulna at 2 Hz for 1 min (120 cycles) per day on three consecutive days. The contralateral left ulna served as the non-loaded control. Investigators were aware of the genotype during animal allocation and loading because the applied forces differed between groups. However, endpoint assessments were performed with investigators blinded to genotype after euthanasia. No adverse events occurred during the experimental procedures.

### Isolation and culture of primary osteoblasts

Primary osteoblasts were isolated from the long bones of 12-week-old female mice as previously described (17, 20). Under sterile conditions, femora, tibiae, humeri, and radii/ulnae were dissected and cleared of surrounding soft tissues. Following washing with phosphate-buffered saline (PBS), the epiphyses were removed, and bone marrow was removed by centrifugation at 12,000 rpm for 1 min at room temperature (RT). The remaining diaphyseal bone was fragmented into approximately 1-2 mm² pieces and subjected to enzymatic digestion in α-minimum essential medium (α-MEM; Lonza, Cat. BE12-169F) containing 1 mg/mL collagenase IV (Sigma-Aldrich, Cat. C5138) for 1 h at 37 °C in a shaking water bath. After two PBS washes, the fragments were transferred to 56 cm² culture dishes containing α-MEM supplemented with 15% fetal bovine serum (FBS; Sigma-Aldrich, Cat. S0615), 1% penicillin-streptomycin, and 1% L-glutamine (Thermo Fisher Scientific, Cat. 25030024). Cultures were maintained for three weeks at 37 °C in a humidified atmosphere containing 5% CO_2_. Subsequently, bone fragments were discarded, and adherent osteoblasts were harvested by trypsinization. Cells isolated from the different bones of each mouse were pooled and expanded in T175 flasks. Experiments were initiated when cultures reached approximately 80% confluence.

### Osteoblast differentiation

Primary murine osteoblasts were seeded at a density of 20,000 cells/cm² and cultured for 48 h to allow cell attachment. Osteogenic differentiation was initiated by supplementing the culture medium with 100 µg/mL (+)-sodium L-ascorbate (Sigma-Aldrich, Cat. A4034) and 5 mmol/L β-glycerophosphate (Sigma-Aldrich, Cat. G5422). The differentiation medium was replaced every three days.

### siRNA transfection

Gene silencing was performed by reverse transfection using Lipofectamine RNAiMAX (Thermo Fisher Scientific, Cat. 13778075), as previously described (21). The transfection mixture contained 0.125% Lipofectamine RNAiMAX and siRNA at a final concentration of 20 nmol/L. Non-targeting siRNA (si*NT*) served as the negative control. Primary murine osteoblasts were transfected with siRNAs targeting *Wnt1*, *Nr4a2*, or *Ctnnb1*, either individually or in the indicated combinations. Following transfection, cells were cultured under osteogenic conditions for the specified experimental periods. The siRNA sequences used in this study are provided in Table 1.

**Table 1.**
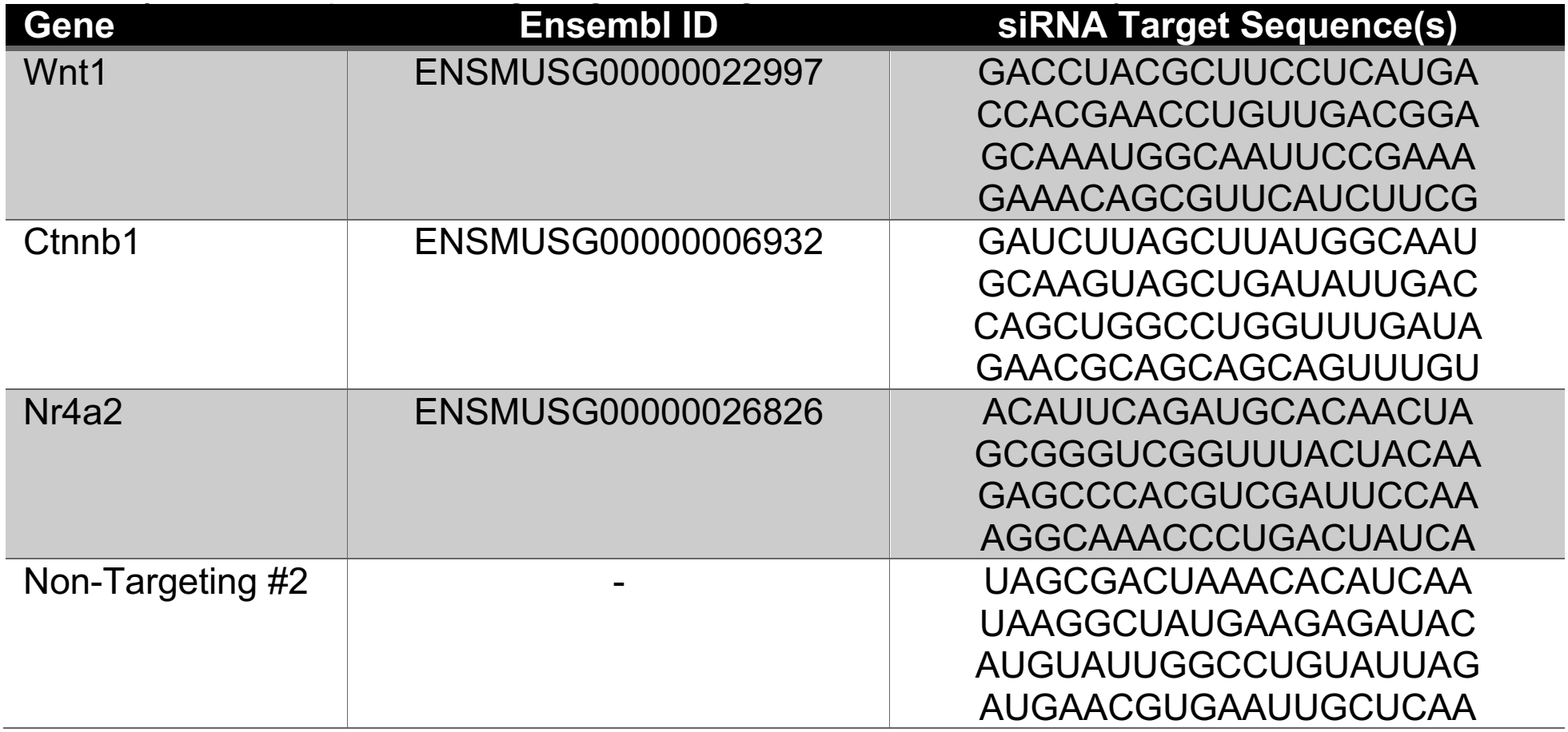
siRNA sequences targeting mouse genes used in this study.

### Cell viability assay

Cell viability was assessed using PrestoBlue Cell Viability Reagent (Thermo Fisher Scientific, Cat. A13261) according to the manufacturer’s instructions. For measurements in 24-well plates, 275 µL of medium was removed from each well, and 25 µL of PrestoBlue reagent was added to the remaining medium. A reagent blank was prepared by mixing PrestoBlue with culture medium at a ratio of 1:10 in a total volume of 100 µL. Following incubation for 1 h at 37 °C and 5% CO_2_, 100 µL of the reaction mixture from each well was transferred to a 96-well plate. Absorbance was measured at 570 nm using a Spark Multimode Microplate Reader (Tecan, Cat. 30086376), and the measurements were corrected for background absorbance using the reagent blank.

### Qualitative and quantitative alkaline phosphatase staining

Alkaline phosphatase (Alp) activity was assessed using previously established histochemical staining and colorimetric assay methods (21, 22). For histochemical staining, cells were washed with PBS and fixed in 4% paraformaldehyde for 10 min at RT. Alp staining reagent (Sigma-Aldrich, Cat. 86R-1KT) was subsequently applied according to the manufacturer’s instructions. After incubation for 1 h at RT in the dark, stained cultures were imaged using a VHX-7000 digital microscope (Keyence).

For quantitative assessment, osteoblasts were cultured in 24-well plates under osteogenic conditions. Alp activity was determined using the Amplite Colorimetric Alkaline Phosphatase Assay Kit (Biomol, Cat. ABD-11950). Following washing with PBS, cells were incubated with the p-nitrophenyl phosphate substrate for 1 h at 37 °C. The resulting absorbance was measured at 405 nm using a Spark Multimode Microplate Reader. Alp activity was normalized to cell viability and expressed relative to the corresponding control group, which was set to 100%.

### Mechanical stimulation of primary osteoblasts

Primary osteoblasts were seeded at a density of 20,000 cells/cm^2^ on collagen-coated glass slides (Flexcell International Corporation, Cat. CS-C) as previously described (17). Briefly, cells were maintained under static conditions (controls) or exposed to laminar fluid flow (LFF) at a shear stress of 10 dynes/cm^2^ for 1 h using the Flexcell Streamer system (Flexcell International Corporation, Cat. STR-4000). RNA was collected immediately (0 h) or 4 h after LFF stimulation.

### RNA isolation, cDNA synthesis and quantitative real-time PCR

Total RNA from cultured osteoblasts was isolated using the RNeasy Mini Kit (Qiagen, Cat. 75142) according to the manufacturer’s instructions. For RNA extraction from skeletal tissue, ulnae were dissected free of surrounding soft tissues, and the epiphyses were removed. Bone marrow was removed by centrifugation at 12,500 rpm for 1 min at RT. The remaining bone samples were transferred into tubes containing 1 mL QIAzol Lysis Reagent (Qiagen, Cat. 79306) and homogenized for 20 s using a Miccra D-9 homogenizer (MICCRA, Cat. 090099). Homogenates were centrifuged at 14,000 rpm for 10 min at 4 °C to remove residual bone fragments. The supernatants were collected, mixed with 200 µL chloroform (VWR, Cat. 22711.290), and centrifuged at 14,000 rpm for 25 min at 4 °C. RNA was subsequently purified using the RNeasy Mini Kit.

For complementary DNA (cDNA) synthesis, 1 µg of total RNA was reverse transcribed using the Omniscript Reverse Transcriptase Kit (Qiagen, Cat. 205113). Quantitative real-time PCR (qRT-PCR) was performed using a QuantStudio 3 Real-Time PCR System (Applied Biosystems). Primer specificity was assessed by melting-curve analysis, and amplification linearity was evaluated using standard curves. Relative gene expression was calculated using the 2^−ΔΔCt^ method, with *B2m* or *Actb* used as internal reference genes. The primer sequences are listed in Table 2.

**Table 2.**
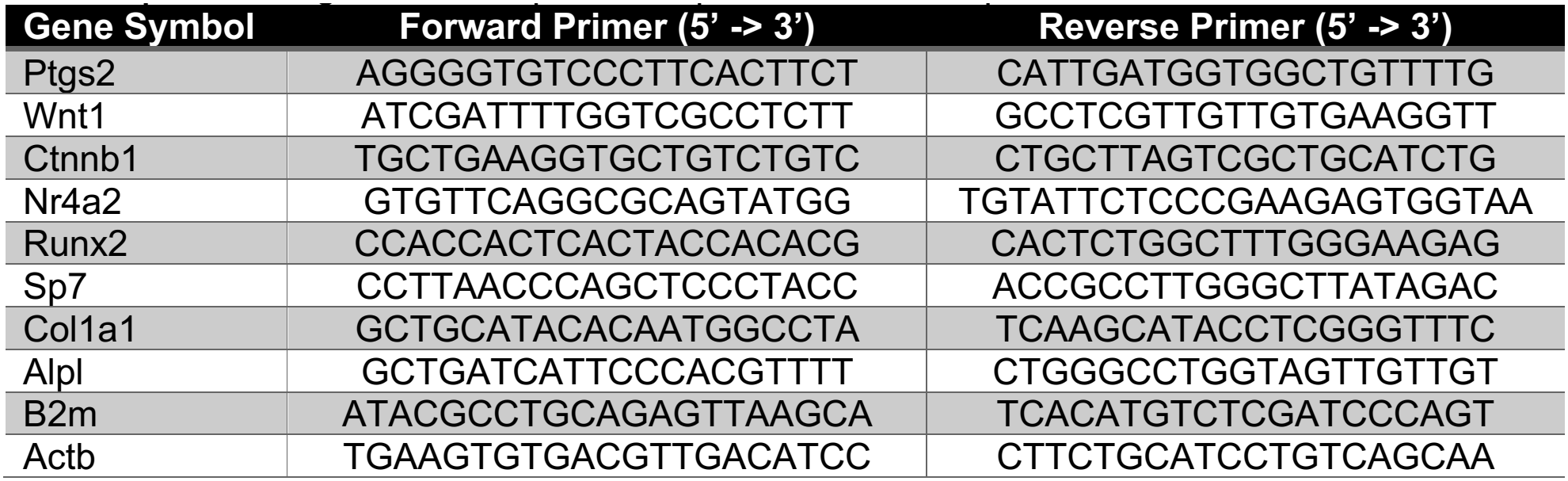
Mouse oligonucleotide primer sequences used for quantitative real-time PCR.

### RNA sequencing (RNA-seq) and bioinformatic analysis

Total RNA was extracted using the RNeasy Mini Kit, and RNA quality and integrity were assessed with an Agilent 2100 Bioanalyzer and RNA 6000 Nano Kit (Agilent Technologies). Library preparation and RNA sequencing were performed by Novogene on an Illumina HiSeq 2500 platform. Sequencing reads were subjected to quality filtering and adapter trimming with fastp. The processed reads were aligned against the mouse reference genome GRCm38.p6 (Ensembl) using STAR, and gene-level read counts were generated with featureCounts. Principal component analysis (PCA) was performed using the pcaExplorer package (23) to assess sample clustering and transcriptional variability. Differential gene expression analysis was performed using DESeq2 (24) in RStudio from gene counts. Genes were considered differentially expressed when log_2_ fold change (log_2_FC) ≥ 0.5 or ≤ -0.5 and the false discovery rate (FDR) was <0.05. Differentially expressed genes (DEGs) were visualized using the EnhancedVolcano package, whereas hierarchical clustering and heatmap generation were performed using pheatmap.

Functional enrichment analysis was performed using Metascape (25) to identify Gene Ontology (GO) terms enriched among the DEGs.

### Microcomputed tomography analysis

Bone microarchitecture was assessed by high-resolution microcomputed tomography (µCT) using a SkyScan 1172 scanner (Bruker) as shown previously (26, 27). Scans were acquired at an isotropic voxel size of 8 µm with an X-ray tube voltage of 50 kV, a current of 200 µA, a 0.5 mm aluminum filter, and a rotation increment of 0.33°. Projection images were reconstructed using NRecon software (Bruker, v1.7.5.9), and the resulting datasets were aligned using DataViewer (Bruker, v1.6.0.0). Cortical bone measurements were obtained from predefined regions of the ulna at distances of 3, 4, and 5 mm from the distal reference point. For each region, 1 mm volume of interest (VOI) was analyzed. Cortical thickness (Ct.Th) and the cross-sectional moment of inertia (MMIx) were quantified using CTAn software (Bruker, v1.20.8.0). Representative images were generated using CTvox software (Bruker, version 3.3.1). Image acquisition and analysis were performed in accordance with the recommendations of the American Society for Bone and Mineral Research (ASBMR) (28).

### Statistical analysis

Data are presented as individual data points and mean ± standard deviation (SD). Statistical comparisons were performed using one-way or two-way analysis of variance (ANOVA), followed by Tukey’s post hoc test for multiple-comparisons, or an unpaired two-tailed Student’s *t*-test, as appropriate. A *P* value < 0.05 was considered statistically significant. Statistical significance is indicated as follows: \**P* < 0.05, \*\**P* < 0.01, and \*\*\**P* < 0.001.

## Results

### The *Wnt1*^G177C^ mutation attenuates cortical adaptation to mechanical loading

Previous studies have established Wnt1 as an important regulator of loading-induced bone formation (14, 17). However, whether the osteogenesis imperfecta-associated *Wnt1*^G177C^ mutation affects skeletal mechanoadaptation remains unclear. To address this question, we subjected wild-type (*Wnt1*^+/+^) and homozygous *Wnt1*^G177C/G177C^ mice to cyclic axial ulna loading. Because differences in bone geometry and mechanical properties can influence the strain generated by a given force, we first performed *ex vivo* strain calibration to determine genotype-specific loading forces (Fig. 1A). In wild-type mice, increasing the applied force from 0.5 to 2.0 N progressively increased bone strain, reaching approximately 2,000 µstrain at 2.0 N (Fig. 1B,D). In contrast, *Wnt1*^G177C/G177C^ ulnae achieved a comparable strain at a substantially lower applied force of 0.5 N (Fig. 1C,D). We therefore selected loading forces of 2.0 N and 0.5 N for wild-type and mutant mice, respectively, to achieve comparable target strains.

**Fig. 1.**
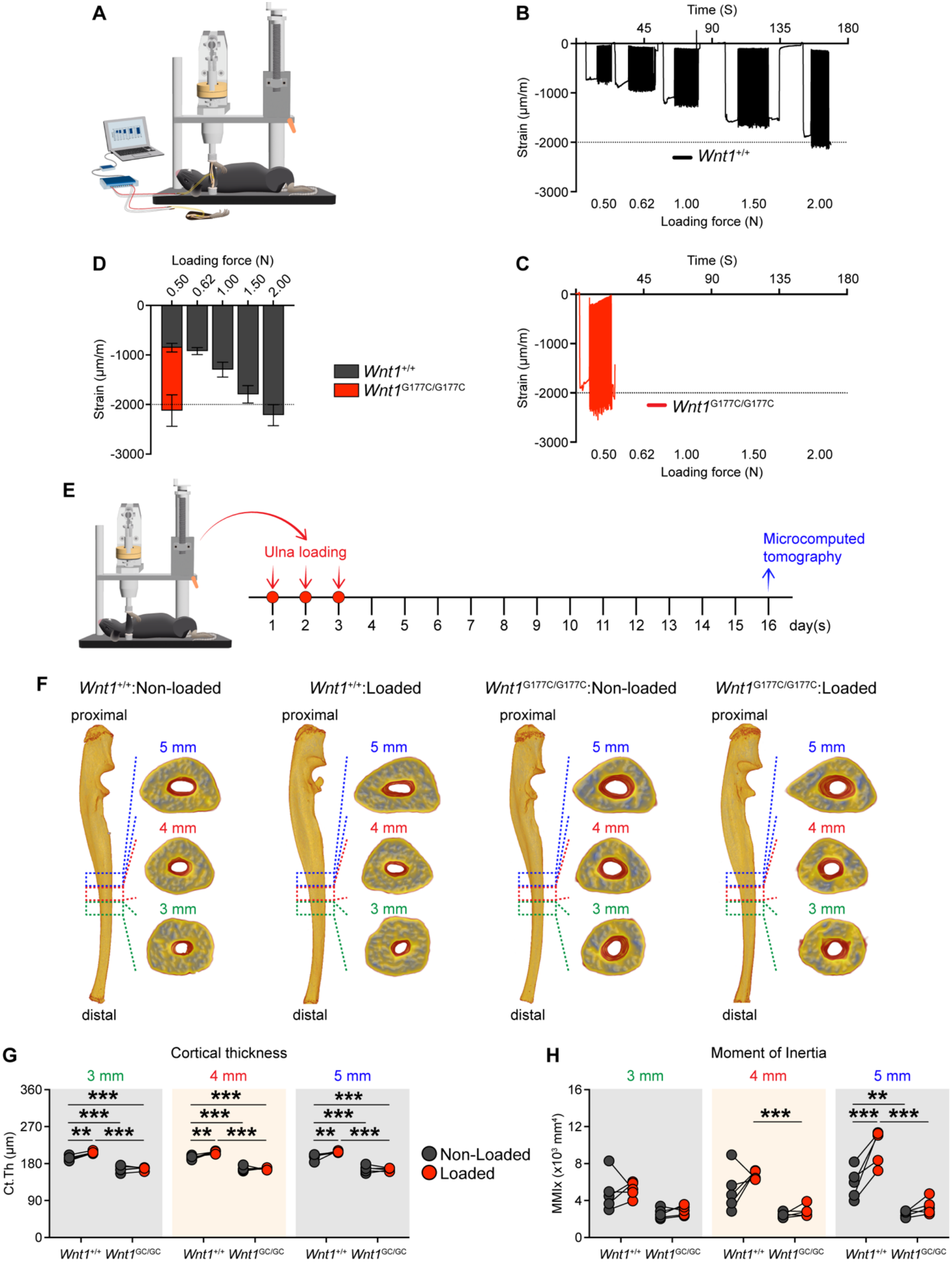
The *Wnt1*^G177C^ mutation attenuates the cortical bone response to mechanical loading. **(A)** Schematic illustration of the experimental setup used for *ex vivo* strain calibration of the ulna. Representative strain gauge recordings obtained from: **(B)** *Wnt1*^+/+^, and **(C)** *Wnt1*^G177C/G177C^ ulnae at the indicated loading forces. **(D)** Force-strain calibration curves illustrating the genotype-specific forces required to generate a peak surface strain of approximately 2,000 µstrain (n=6/group). **(E)** Schematic representation of the *in vivo* ulna-loading protocol. 12-week-old female *Wnt1*^+/+^ and *Wnt1*^G177C/G177C^ mice underwent cyclic axial loading of the right ulna on three consecutive days using genotype-specific peak forces of 2.0 N and 0.5 N, respectively. The contralateral left ulna served as the non-loaded control. Mice were euthanized on day 16 for microcomputed tomography (µCT) analysis. **(F)** Representative three-dimensional µCT reconstructions of loaded and non-loaded ulnae from both genotypes, including transverse sections at 3, 4, and 5 mm from the distal reference point. µCT quantification of: **(G)** cortical thickness (Ct.Th), and **(H)** cross-sectional moment of inertia (MMIx) at the indicated positions (n=5/group). Lines connect paired loaded and non-loaded ulnae from individual mice. Statistical significance was assessed using two-way analysis of variance (ANOVA), followed by Tukey’s post hoc test. \*\**P* < 0.01 and \*\*\**P* < 0.001.

Following calibration, mice underwent cyclic axial ulna loading on three consecutive days, and cortical bone architecture was assessed by microcomputed tomography (µCT) on day 16 (Fig. 1E). Representative three-dimensional reconstructions and transverse sections illustrated differences in cortical bone morphology between wild-type and mutant mice (Fig. 1F). Quantitative µCT analysis revealed that mechanical loading significantly increased cortical thickness in wild-type mice at all three analyzed locations (3, 4, and 5 mm), whereas *Wnt1*^G177C/G177C^ mice exhibited no significant loading-induced increase (Fig. 1G). Moreover, mutant mice exhibited significantly lower cortical thickness than wild-type mice at all three locations, irrespective of loading conditions (Fig. 1G). We further assessed cortical bone geometry by measuring the cross-sectional moment of inertia (MMIx). Although wild-type mice generally exhibited higher MMIx values, genotype-associated differences varied along the ulnar shaft (Fig. 1H). Specifically, loaded wild-type mice showed significantly higher MMIx values than loaded mutant mice at the 4- and 5-mm locations (Fig. 1H). Together, these findings indicate that the *Wnt1*^G177C^ mutation is associated with an attenuated cortical response to mechanical loading despite comparable target strains.

### Integrated transcriptomic analyses identify *Nr4a2* as a candidate regulator of *Wnt1*-associated mechanotransduction

To identify molecular changes associated with the attenuated cortical response in *Wnt1*^G177C/G177C^ mice, we performed RNA-seq on ulnae collected on day 4 after three consecutive days of cyclic axial loading (Fig. 2A). Principal component analysis (PCA) revealed distinct transcriptional profiles among the experimental groups, with the first two principal components accounting for 48.64% and 12.30% of the total variance, respectively (Fig. 2B). Differential gene expression analysis identified 2,730 differentially expressed genes (DEGs) in loaded compared with non-loaded wild-type ulnae, including 1,566 upregulated and 1,164 downregulated genes (Fig. 2C). Comparison of loaded mutant and loaded wild-type ulnae identified 2,204 DEGs, comprising 971 upregulated and 1,233 downregulated genes in mutant mice relative to wild-type controls (Fig. 2D). Of these, 1,631 genes overlapped between the two comparisons, whereas 1,099 and 573 genes were unique to the respective comparisons (Fig. 2E). Functional enrichment analysis using Metascape identified biological processes related to skeletal system development, ossification, extracellular matrix organization, muscle structure development, and vasculature development among the overlapping DEGs (Fig. 2F). These findings indicate that the observed transcriptional alterations involve biological processes relevant to skeletal development and adaptation. However, RNA-seq of whole ulnae reflects transcriptional changes across multiple cell populations and cannot distinguish osteoblast-specific responses. To identify candidate regulators associated with *Wnt1*-dependent osteoblast mechanotransduction, we therefore integrated the 1,631 overlapping DEGs with our previously published RNA-seq dataset from primary osteoblasts subjected to laminar fluid flow (LFF) following siRNA-mediated *Wnt1* silencing (17) (Fig. 2G). This comparison identified 21 shared genes, of which 15 exhibited concordant expression patterns and 6 showed opposite patterns between the datasets (Fig. 2G). Among the 15 concordantly regulated genes, nuclear receptor subfamily 4, group A, member 2 (*Nr4a2*) was prioritized for functional investigation because it encodes a transcriptional regulator previously implicated in osteogenic gene expression and osteoblast differentiation (29, 30), making it a biologically relevant candidate linking *Wnt1*-associated signaling to mechanically induced osteogenic responses (Fig. 2H). Collectively, these findings demonstrate substantial transcriptional differences associated with mechanical loading and the *Wnt1*^G177C/G177C^ mutation and highlight *Nr4a2* as a candidate regulator warranting further investigation.

**Fig. 2.**
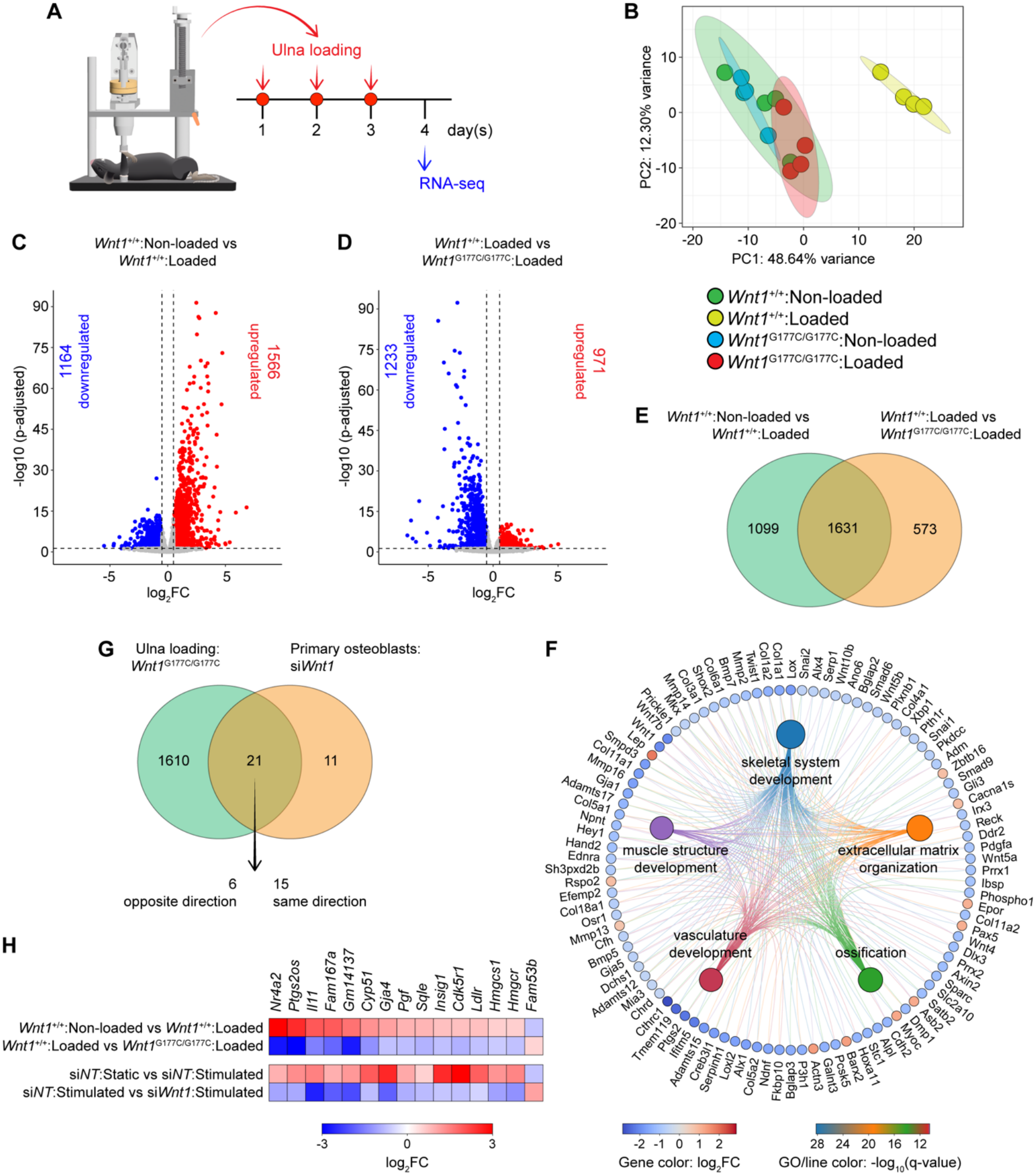
The *Wnt1*^G177C^ mutation alters the transcriptional response to mechanical loading. **(A)** Schematic overview of the experimental design. Ulnae were collected on day 4 following three consecutive days of mechanical loading for RNA sequencing (RNA-seq). **(B)** Principal component analysis (PCA) of RNA-seq data from loaded and non-loaded *Wnt1*^+/+^ and *Wnt1*^G177C/G177C^ ulnae (n=4/group). **(C)** Volcano plot showing differentially expressed genes (DEGs) between loaded and non-loaded wild-type ulnae, identifying 2,730 DEGs (1,566 upregulated and 1,164 downregulated). **(D)** Volcano plot comparing loaded wild-type and loaded mutant ulnae, identifying 2,204 DEGs (971 upregulated and 1,233 downregulated in mutant ulnae). **(E)** Venn diagram showing the overlap of 1,631 DEGs between the indicated comparisons. **(F)** Metascape Gene Ontology (GO) enrichment analysis of overlapping DEGs, highlighting the five most enriched biological processes, including skeletal system development, ossification, extracellular matrix organization, muscle structure development and vasculature development. **(G)** Comparison of the *in vivo* RNA-seq dataset with previously published RNA-seq data from mechanically stimulated primary osteoblasts following *Wnt1* knockdown (17), identifying 21 shared genes, including 15 with concordant expression patterns. **(H)** Heatmap showing the expression pattern of 15 concordantly regulated DEGs identified through integration of the *in vivo* ulna RNA-seq dataset and the previously published RNA-seq dataset from mechanically stimulated primary osteoblasts following *Wnt1* knockdown.

### The *Wnt1*^G177C^ mutation attenuates mechanically induced osteogenic gene expression in primary osteoblasts

Having identified *Nr4a2* as a candidate regulator through integrated transcriptomic analysis, we next investigated whether the *Wnt1*^G177C^ mutation alters its mechanically induced expression in osteoblasts. We isolated primary osteoblasts from *Wnt1*^+/+^ and *Wnt1*^G177C/G177C^ mice and exposed them to LFF at 10 dynes/cm^2^ for 1 h (Fig. 3A). To confirm cellular responsiveness to mechanical stimulation, we first assessed the expression of the mechanosensitive gene prostaglandin-endoperoxide synthase 2 (*Ptgs2*) immediately after LFF (0 h). Mechanical stimulation significantly increased *Ptgs2* expression in osteoblasts from both genotypes, indicating that mutant osteoblasts retained the ability to respond to mechanical stimulation (Fig. 3B). We next examined *Nr4a2* expression at the same time point. LFF significantly increased *Nr4a2* expression in *Wnt1*^+/+^ osteoblasts, whereas *Wnt1*^G177C/G177C^ osteoblasts exhibited a blunted response (Fig. 3C). In our previous study, we demonstrated that LFF increases the expression of the osteogenic transcription factors *Runx2* and *Sp7*, 4 h after stimulation (17). We therefore investigated whether the *Wnt1*^G177C^ mutation also affects their mechanically induced expression. Consistent with our previous findings, LFF significantly increased *Runx2* and *Sp7* expression in wild-type osteoblasts, whereas mutant osteoblasts showed no significant induction of either gene (Fig. 3D,E). Furthermore, mutant osteoblasts exhibited significantly lower *Runx2* and *Sp7* expression than wild-type cells under both static and mechanically stimulated conditions. Together, these findings indicate that the *Wnt1*^G177C^ mutation attenuates mechanically induced *Nr4a2* expression and osteogenic transcriptional responses while preserving the induction of mechanosensitive *Ptgs2* expression.

**Fig. 3.**
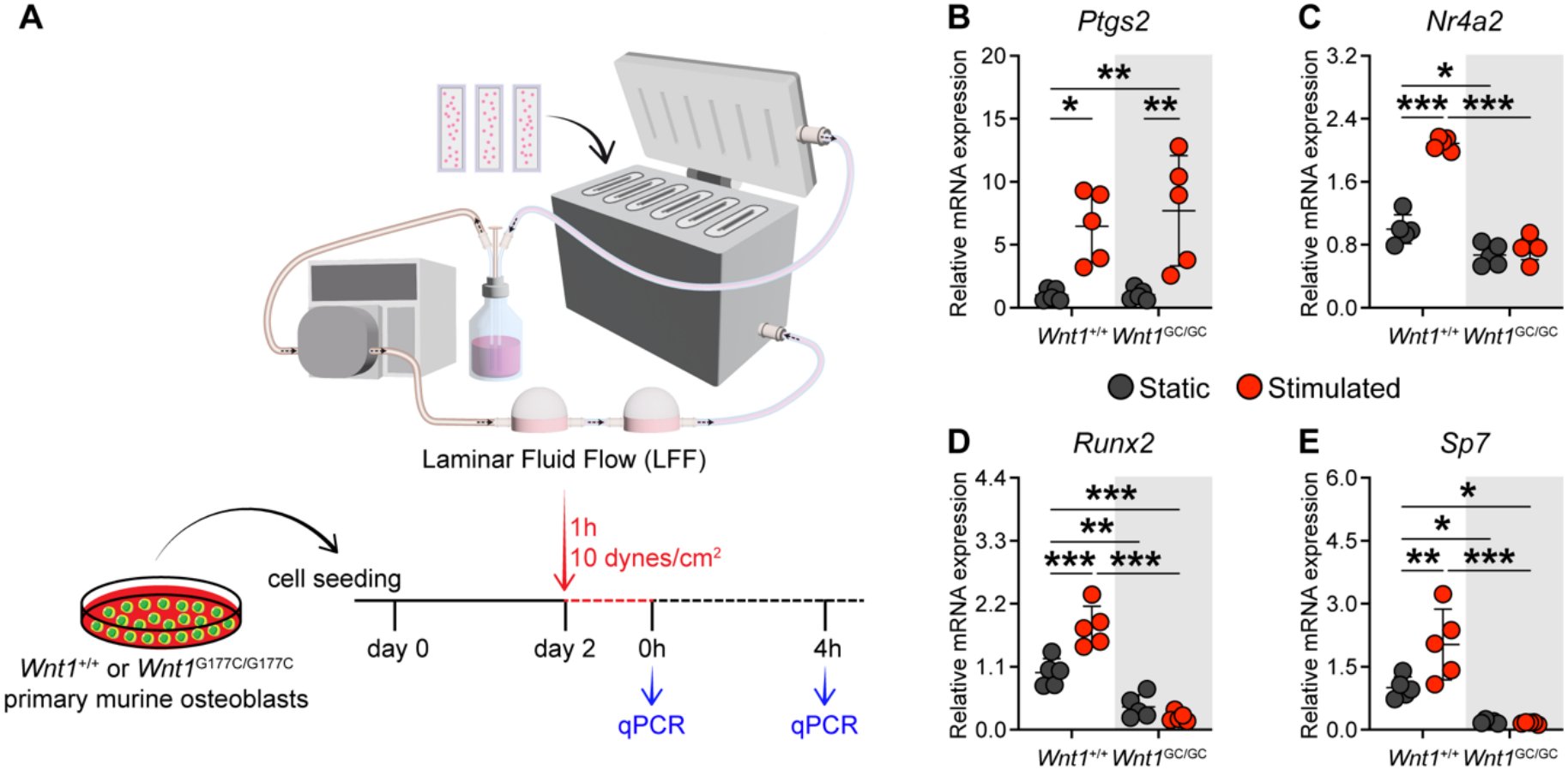
The *Wnt1*^G177C^ mutation impairs mechanically induced osteogenic gene expression in primary osteoblasts. **(A)** Schematic overview of the laminar fluid flow (LFF) experiment using primary osteoblasts isolated from *Wnt1*^+/+^ and *Wnt1*^G177C/G177C^ mice. Cells were exposed to LFF (10 dynes/cm²) for 1 h, and gene expression was assessed immediately (0 h) or 4 h after stimulation. **(B, C)** Quantitative real-time PCR (qRT-PCR) analysis of *Ptgs2* and *Nr4a2* expression immediately after LFF stimulation (n=5/group). **(D, E)** qRT-PCR analysis of the osteogenic transcription factors *Runx2* and *Sp7* 4 h after stimulation (n=5/group). Data are presented as individual data points with mean ± standard deviation (SD). Statistical significance was assessed using two-way ANOVA followed by Tukey’s post hoc test. \**P* < 0.05, \*\**P* < 0.01, and \*\*\**P* < 0.001.

### *Nr4a2* silencing impairs osteoblast differentiation

The attenuated mechanically induced *Nr4a2* response in mutant osteoblasts prompted us to investigate whether *Nr4a2* contributes to osteoblast differentiation. We silenced *Nr4a2* in primary murine osteoblasts using small interfering RNA (siRNA) and induced osteogenic differentiation for six days following an initial two-day transfection period (Fig. 4A). Quantitative real-time PCR (qRT-PCR) confirmed significantly reduced *Nr4a2* expression compared with osteoblasts transfected with non-targeting siRNA (si*NT*) (Fig. 4B). Qualitative Alp staining revealed markedly reduced osteogenic differentiation following *Nr4a2* silencing (Fig. 4C). Consistently, quantitative analysis demonstrated significantly reduced cellular Alp activity (Fig. 4D). Although *Nr4a2* knockdown also significantly reduced cell viability (Fig. 4E), cellular Alp activity remained significantly reduced after normalization to cell viability (Fig. 4D). To further characterize the effects of *Nr4a2* depletion on osteoblast differentiation, we assessed the expression of key osteogenic markers. *Nr4a2* silencing did not significantly affect *Runx2*, *Sp7*, or collagen, type I, alpha 1 (*Col1a1*) expression (Fig. 4F-H), but significantly reduced *Alpl* expression compared with si*NT*-transfected osteoblasts (Fig. 4I). Together, these findings suggest that *Nr4a2* contributes to the regulation of osteoblast differentiation and Alp expression and activity.

**Fig. 4.**
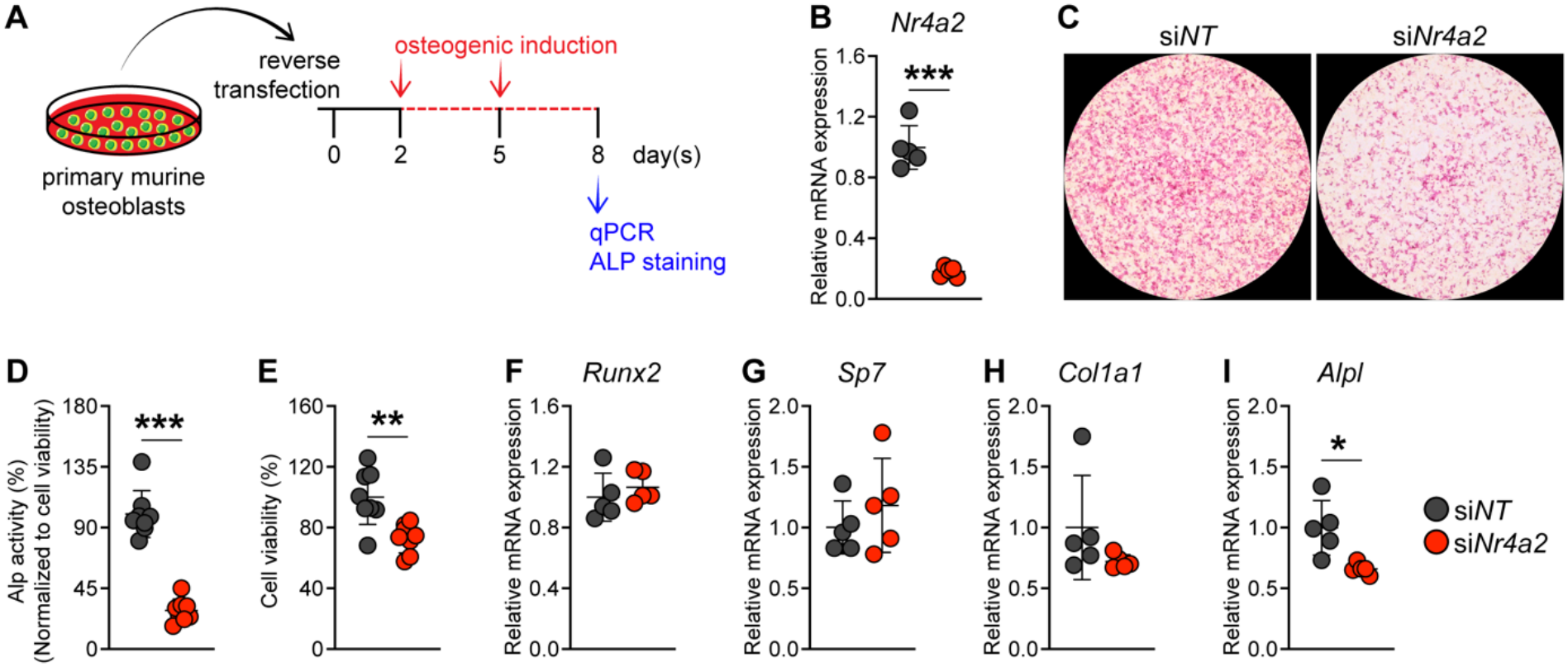
*Nr4a2* knockdown impairs osteoblast differentiation. **(A)** Schematic overview of siRNA-mediated *Nr4a2* knockdown in primary murine osteoblasts, followed by osteogenic differentiation. Cells were transfected for 2 days and subsequently differentiated for 6 days. **(B)** Quantitative analysis of *Nr4a2* mRNA expression following transfection with non-targeting siRNA (si*NT*) or *Nr4a2*-specific siRNA (si*Nr4a2*) (n=5/group). **(C)** Representative alkaline phosphatase (Alp) staining of si*NT*- and si*Nr4a2*-transfected osteoblasts (n=8/group). **(D)** Quantification of cellular Alp activity (n=8/group). **(E)** Assessment of cell viability (n=8/group). **(F-I)** qRT-PCR analysis of the osteogenic markers *Runx2*, *Sp7*, *Col1a1*, and *Alpl*. Data are presented as individual data points with mean ± SD. Statistical significance was assessed using an unpaired, two-tailed Student’s *t*-test. \**P* < 0.05, \*\**P* < 0.01, and \*\*\**P* < 0.001.

### *Wnt1* silencing reduces *Nr4a2* expression and impairs osteoblast differentiation

Having established a functional contribution of *Nr4a2* to osteoblast differentiation, we next examined its relationship with *Wnt1*. We performed individual and combined siRNA-mediated knockdown of *Wnt1* and *Nr4a2* in primary murine osteoblasts (Fig. 5A). qRT-PCR confirmed significant knockdown of the respective target genes (Fig. 5B,C). Notably, *Wnt1* silencing significantly reduced *Nr4a2* expression, whereas *Nr4a2* knockdown did not significantly alter *Wnt1* expression, suggesting a potential unidirectional regulatory relationship between *Wnt1* and *Nr4a2* (Fig. 5B,C). Qualitative Alp staining revealed markedly reduced osteoblast differentiation following individual or combined knockdown of *Wnt1* and *Nr4a2* (Fig. 5D). Consistently, cellular Alp activity significantly decreased in all knockdown groups compared with si*NT*-transfected osteoblasts, with no additional detectable reduction following combined knockdown (Fig. 5E). Although *Nr4a2* silencing also reduced cell viability, the decrease in cellular Alp activity was more pronounced (Fig. 5F). Furthermore, *Alpl* expression significantly decreased following individual or combined knockdown of *Wnt1* and *Nr4a2* (Fig. 5G). Together, these findings indicate that *Wnt1* contributes to the regulation of *Nr4a2* expression and suggest that both factors participate in potentially overlapping mechanisms controlling osteoblast differentiation.

**Fig. 5.**
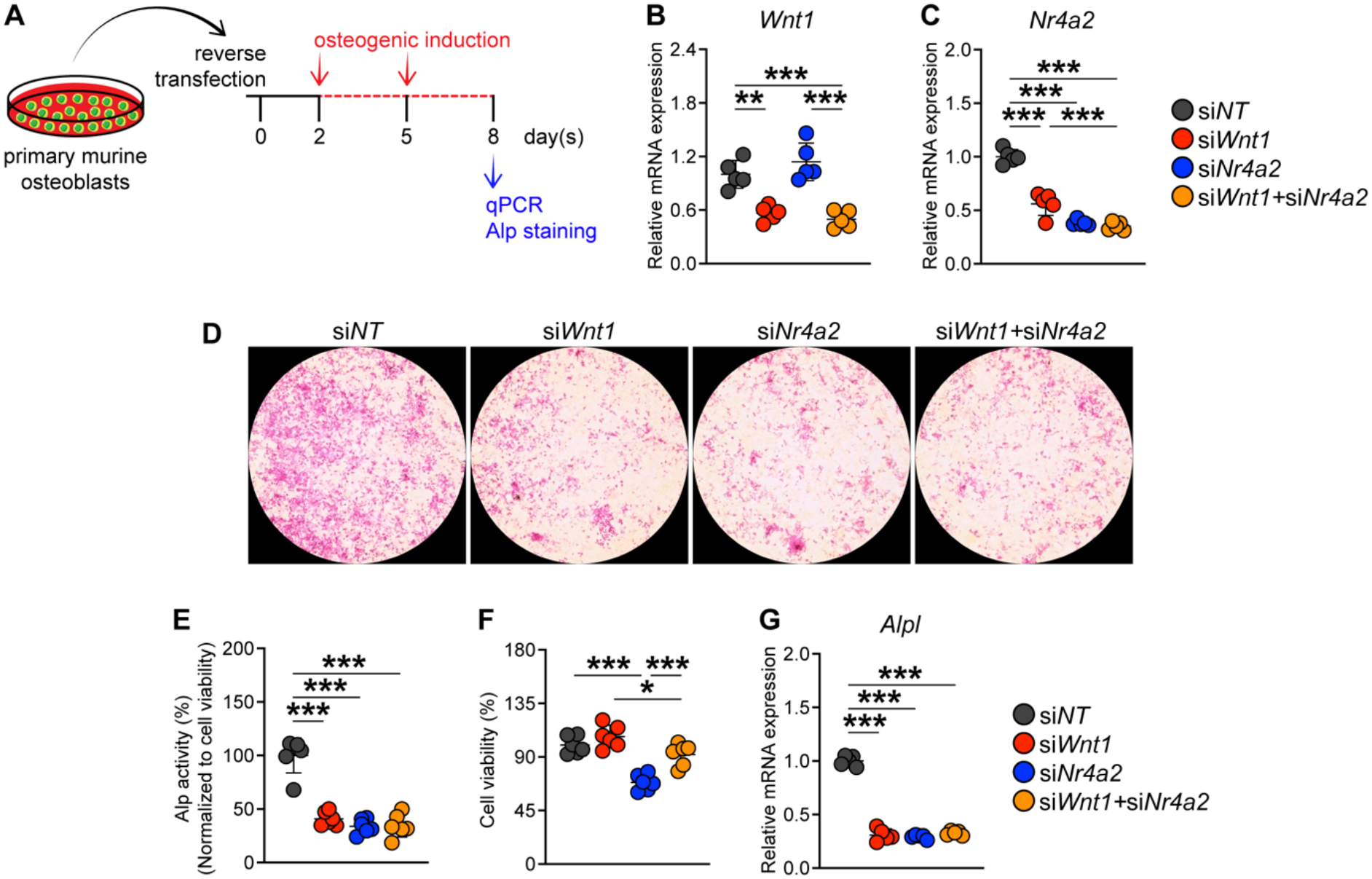
*Wnt1* and *Nr4a2* regulate osteoblast differentiation through overlapping mechanisms. **(A)** Schematic overview of single and combined siRNA-mediated knockdown of *Wnt1* and *Nr4a2* in primary murine osteoblasts. Cells were transfected for 2 days with si*NT*, si*Wnt1*, si*Nr4a2*, and si*Wnt1*+si*Nr4a2*, followed by 6 days of osteogenic differentiation. **(B,C)** qRT-PCR analysis of *Wnt1* and *Nr4a2* expression following the indicated knockdown treatments (n=5/group). **(D)** Representative Alp staining (n=6/group). **(E)** Quantification of cellular Alp activity (n=6/group). **(F)** Assessment of cell viability (n=6/group). **(G)** Quantification of *Alpl* mRNA expression (n=5/group). Data are presented as individual data points with mean ± SD. Statistical significance was assessed using one-way ANOVA followed by Tukey’s post hoc test. \**P* < 0.05, \*\**P* < 0.01, and \*\*\**P* < 0.001.

### *Wnt1* and β-catenin contribute to overlapping mechanisms regulating osteoblast differentiation

Given the established role of canonical Wnt/β-catenin signaling in osteoblast differentiation studies (8, 9, 31), we next investigated whether β-catenin contributes to *Wnt1*-associated osteogenic responses in our experimental system. We first silenced *Ctnnb1*, the gene encoding β-catenin, in primary murine osteoblasts (Supplementary Fig. 1A). qRT-PCR confirmed significantly reduced *Ctnnb1* expression (Supplementary Fig. 1B). Consistent with the established osteogenic role of β-catenin, *Ctnnb1* silencing markedly reduced qualitative Alp staining and cellular Alp activity, despite significantly increased cell viability (Supplementary Fig. 1C-E). Furthermore, *Alpl* expression significantly decreased, whereas *Runx2*, *Sp7*, and *Col1a1* expression remained unchanged (Supplementary Fig. 1F-I). We subsequently examined the functional relationship between *Wnt1* and β-catenin by performing individual and combined knockdown of *Wnt1* and *Ctnnb1* (Fig. 6A). qRT-PCR confirmed significant knockdown of both genes and revealed that *Wnt1* silencing did not significantly affect *Ctnnb1* mRNA expression, whereas *Ctnnb1* knockdown did not alter *Wnt1* expression (Fig. 6B,C). Because canonical Wnt signaling predominantly regulates β-catenin through protein stabilization and subcellular localization, unchanged *Ctnnb1* mRNA expression does not exclude Wnt1-dependent regulation of β-catenin activity. Qualitative Alp staining demonstrated reduced osteoblast differentiation following individual or combined knockdown of *Wnt1* and *Ctnnb1* (Fig. 6D). Similarly, cellular Alp activity significantly decreased in all knockdown groups compared with si*NT*-transfected osteoblasts, without an additional detectable reduction following combined depletion (Fig. 6E). Cell viability remained unchanged among the experimental groups (Fig. 6F), whereas *Alpl* expression significantly decreased following individual or combined knockdown (Fig. 6G). Together, these findings suggest that *Wnt1* and β-catenin contribute to potentially overlapping regulatory mechanisms involved in osteoblast differentiation.

**Fig. 6.**
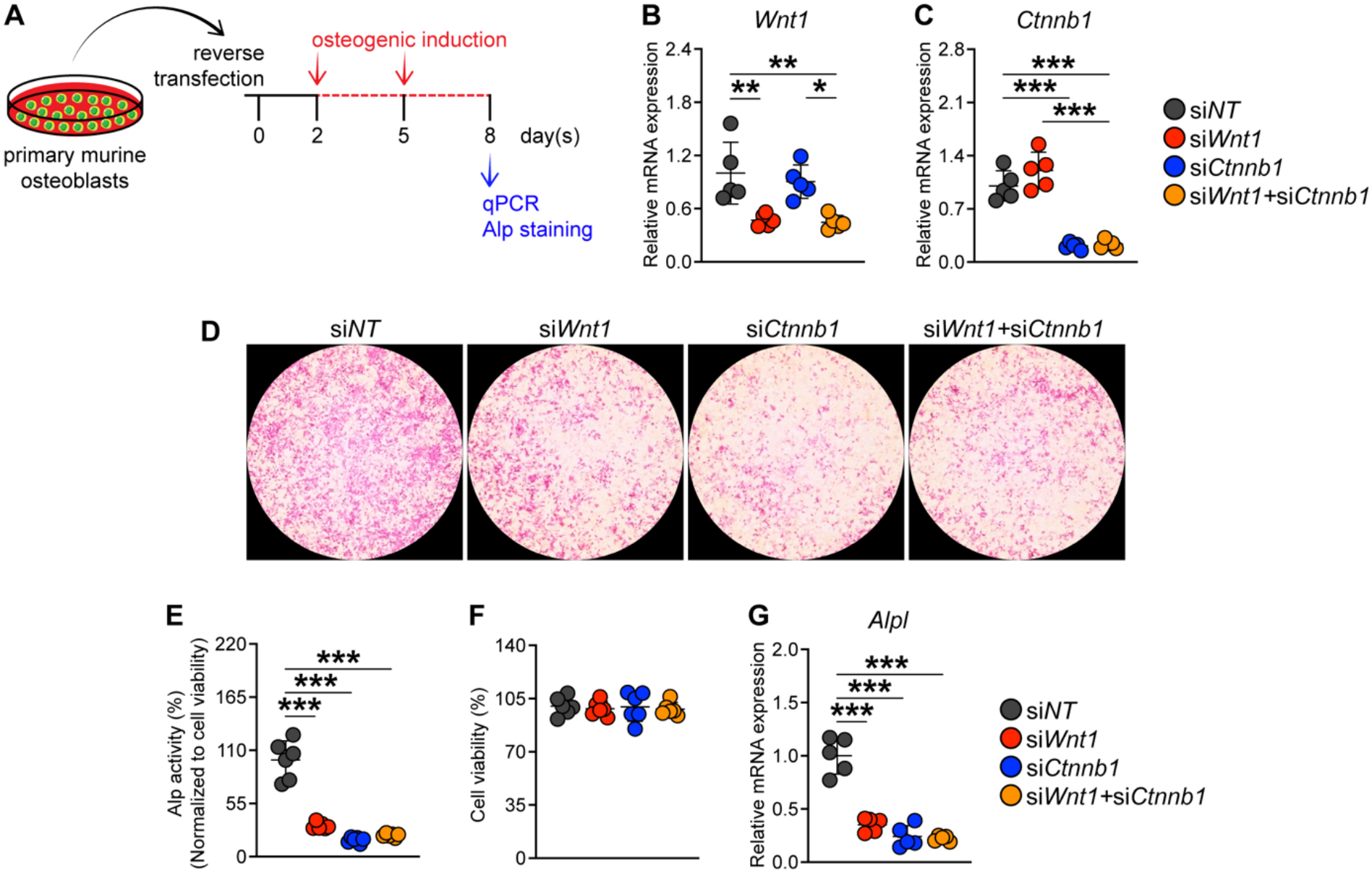
*Wnt1* and β-catenin contribute to osteoblast differentiation. **(a)** Schematic overview of single and combined siRNA-mediated knockdown of *Wnt1* and *Ctnnb1* in primary murine osteoblasts. Cells were transfected for 2 days with si*NT*, si*Wnt1*, si*Ctnnb1*, and si*Wnt1*+si*Ctnnb1*, followed by 6 days of osteogenic differentiation. **(B,C)** qRT-PCR analysis of *Wnt1* and *Ctnnb1* expression following the indicated knockdown treatments (n=5/group). **(D)** Representative Alp staining (n=6/group). **(E)** Quantification of cellular Alp activity (n=6/group). **(F)** Assessment of cell viability (n=6/group). **(G)** Quantification of *Alpl* mRNA expression (n=5/group). Data are presented as individual data points with mean ± SD. Statistical significance was assessed using one-way ANOVA followed by Tukey’s post hoc test. \**P* < 0.05, \*\**P* < 0.01, and \*\*\**P* < 0.001.

### *Ctnnb1* silencing reduces *Nr4a2* expression during osteoblast differentiation

Having established that *Wnt1* and β-catenin contribute to osteoblast differentiation, we next investigated whether β-catenin influences *Nr4a2* expression. We performed individual and combined siRNA-mediated knockdown of *Ctnnb1* and *Nr4a2* in primary murine osteoblasts (Fig. 7A). qRT-PCR confirmed significant silencing of both genes and revealed that *Ctnnb1* knockdown significantly reduced *Nr4a2* expression, whereas *Nr4a2* silencing did not significantly alter *Ctnnb1* expression (Fig. 7B,C). These findings suggest that β-catenin may contribute to the regulation of *Nr4a2* expression. Qualitative Alp staining revealed markedly reduced osteoblast differentiation following individual or combined knockdown of *Ctnnb1* and *Nr4a2* (Fig. 7D). Consistently, cellular Alp activity significantly decreased in all knockdown groups compared with si*NT*-transfected osteoblasts, with no additional detectable reduction following combined knockdown (Fig. 7E). *Nr4a2* silencing also reduced cell viability, although the decrease in cellular Alp activity remained pronounced (Fig. 7F). Furthermore, *Alpl* expression significantly decreased following individual or combined knockdown of *Ctnnb1* and *Nr4a2* (Fig. 7G). Together with the reduced *Nr4a2* expression following *Wnt1* silencing, these findings suggest that *Nr4a2* may function within a regulatory network involving *Wnt1* and β-catenin during osteoblast differentiation.

**Fig. 7.**
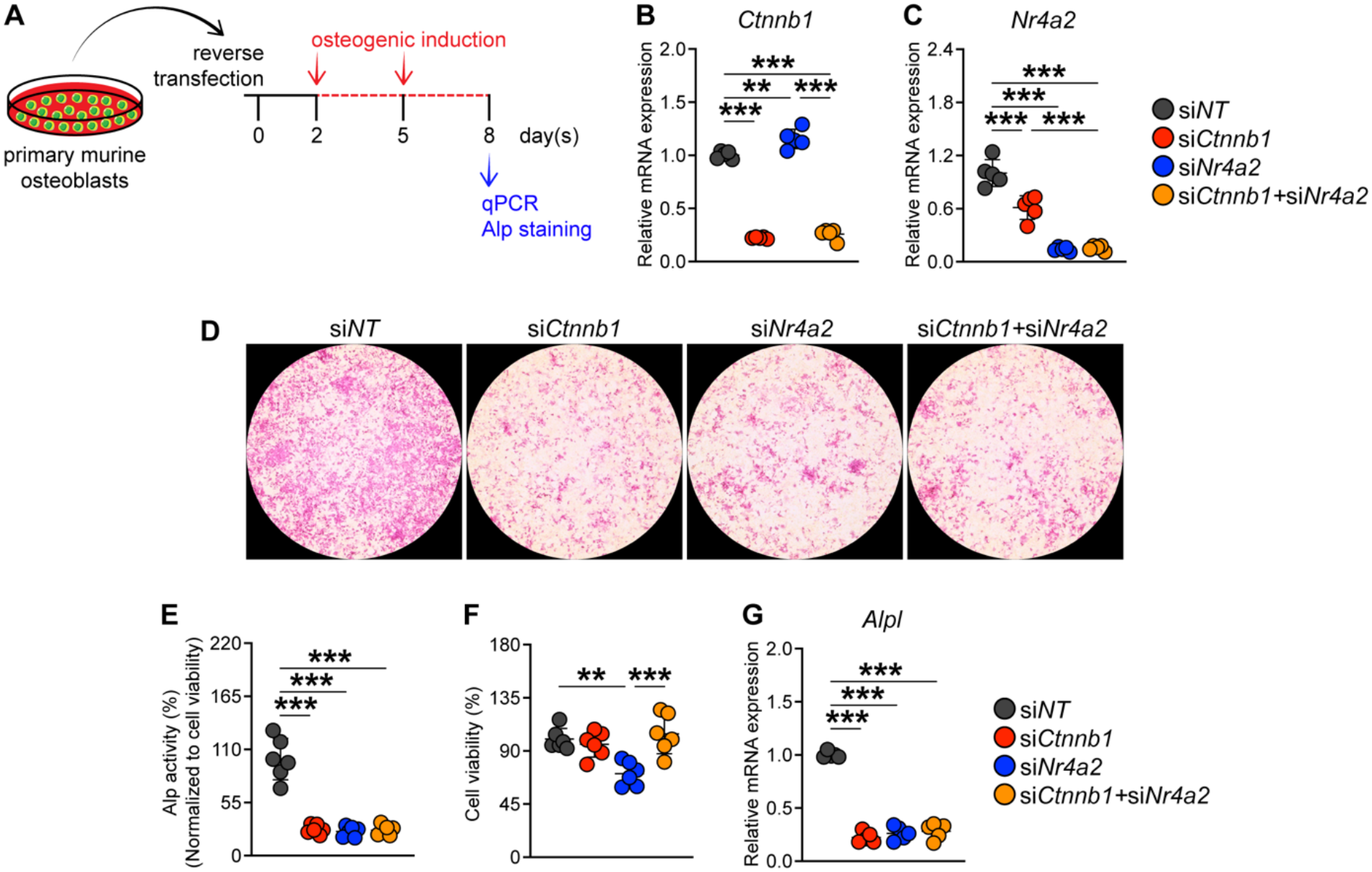
*β-Catenin* and *Nr4a2* regulate osteoblast differentiation through overlapping mechanisms. **(a)** Schematic overview of single and combined siRNA-mediated knockdown of *Ctnnb1* and *Nr4a2* in primary murine osteoblasts. Cells were transfected for 2 days with si*NT*, si*Ctnnb1*, si*Nr4a2*, and si*Ctnnb1*+si*Nr4a2*, followed by 6 days of osteogenic differentiation. **(B,C)** qRT-PCR analysis of *Ctnnb1* and *Nr4a2* expression following the indicated knockdown treatments (n=5/group). **(D)** Representative Alp staining (n=6/group). **(E)** Quantification of cellular Alp activity (n=6/group). **(F)** Assessment of cell viability (n=6/group). **(G)** Quantification of *Alpl* mRNA expression (n=5/group). Data are presented as individual data points with mean ± SD. Statistical significance was assessed using one-way ANOVA followed by Tukey’s post hoc test. \**P* < 0.05, \*\**P* < 0.01, and \*\*\**P* < 0.001.

Based on these findings, we propose a working model integrating the skeletal loading phenotype with the osteoblast experiments (Fig. 8). In wild-type mice, mechanical loading promotes cortical bone adaptation and induces osteogenic transcriptional responses, including *Nr4a2* expression. In contrast, *Wnt1*^G177C/G177C^ mice exhibit an attenuated cortical response and blunted mechanically induced osteogenic gene expression. Our knockdown experiments further suggest that *Wnt1*-associated β-catenin signaling may contribute to *Nr4a2* expression and osteoblast differentiation. These findings support a hypothetical regulatory model involving *Wnt1*, *β-catenin*, and *Nr4a2*, although the direct molecular interactions and the contribution of *Nr4a2* to loading-induced bone formation remain to be established.

**Fig. 8.**
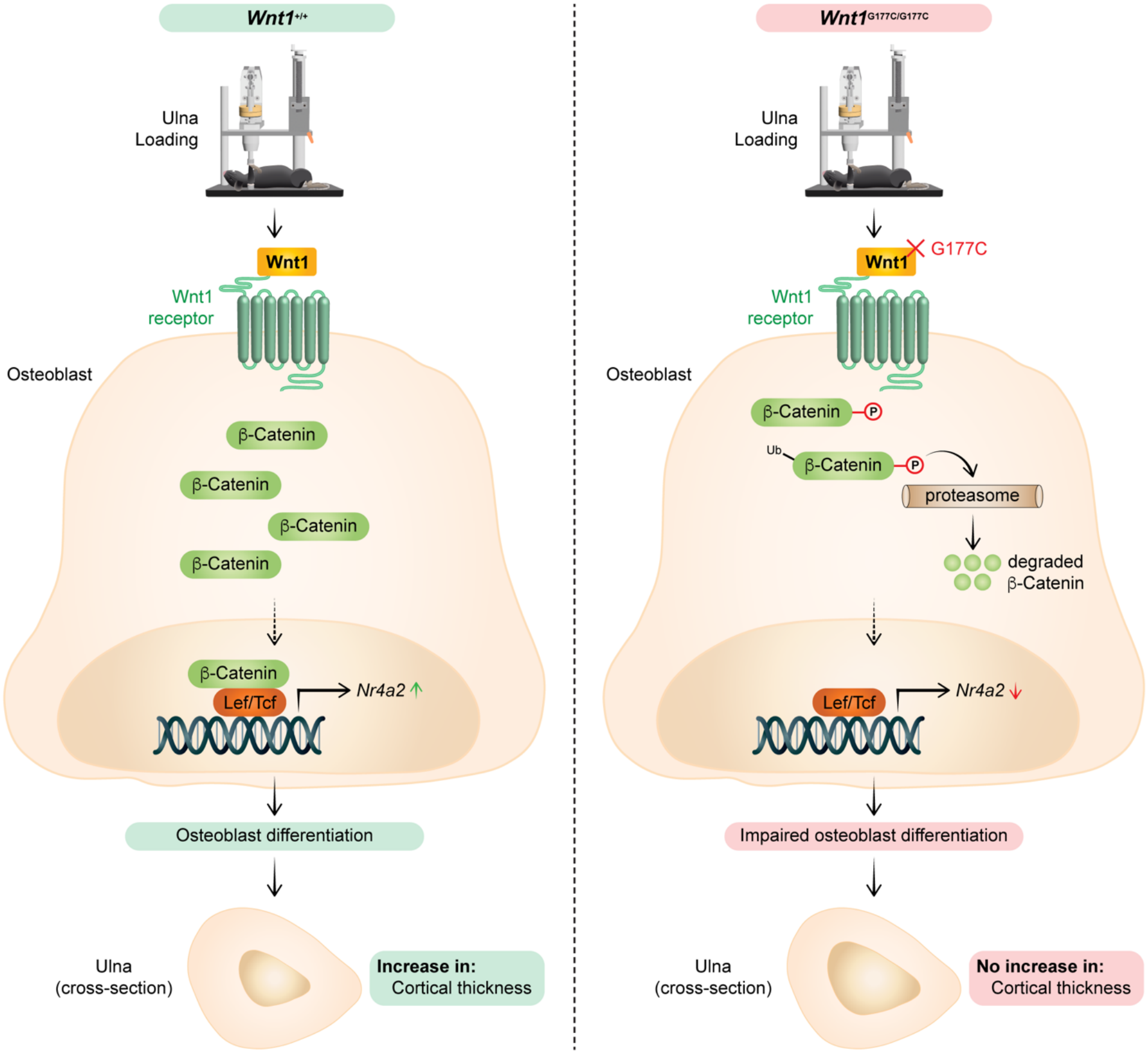
Proposed model of *Wnt1*-associated mechanotransduction and *Nr4a2* regulation. Schematic illustration of the proposed mechanisms underlying the differential responses to mechanical loading in *Wnt1*^+/+^ (left) and *Wnt1*^G177C/G177C^ mice (right). In *Wnt1*^+/+^ mice, mechanical loading induces *Wnt1*-associated signaling, potentially promoting β-catenin stabilization and *Nr4a2* expression, thereby supporting osteoblast differentiation and increased cortical thickness. In contrast, the *Wnt1*^G177C^ mutation may attenuate β-catenin-associated signaling and *Nr4a2* induction, potentially contributing to impaired osteoblast differentiation and a reduced cortical bone response to mechanical loading.

## Discussion

In this study, we investigated the impact of the osteogenesis imperfecta type XV-associated *Wnt1*^G177C^ mutation on skeletal mechanoadaptation and identified *Nr4a2* as a candidate regulator of *Wnt1*-associated osteoblast response to mechanical stimulation. Our findings demonstrate that the mutation attenuates cortical adaptation to mechanical loading and impairs specific mechanically induced osteogenic transcriptional responses. Furthermore, functional experiments demonstrate that *Nr4a2* contributes to osteoblast differentiation and suggest that its expression may be influenced by *Wnt1*-associated β-catenin signaling. Together, these findings provide new insights into the molecular mechanisms potentially contributing to skeletal fragility in *Wnt1*-associated bone disorders.

Pathogenic WNT1 variants cause early-onset osteoporosis and osteogenesis imperfecta, highlighting the importance of *Wnt1* in skeletal integrity (11, 12, 32, 33). Previous studies have demonstrated that *Wnt1*^G177C/G177C^ mice exhibit reduced bone mass, impaired bone matrix quality, and increased skeletal fragility (15). Our findings extend these observations by demonstrating that the mutation is also associated with impaired skeletal adaptation to mechanical loading. Wnt signaling plays a central role in skeletal mechanotransduction, particularly through the suppression of osteocytic sclerostin and the activation of osteoanabolic pathways (3, 5, 14). In our previous study, we demonstrated that mechanical stimulation promotes osteoblast differentiation through *Wnt1*-associated β-catenin signaling and the downstream mediator *Plat* (17). Interestingly, *Wnt1*^G177C/G177C^ mice retain anabolic responses to parathyroid hormone and activating low density lipoprotein receptor-related protein 5 (*Lrp5*) mutations (15), indicating that *Wnt1* dysfunction does not abolish all bone-forming mechanisms. Thus, the attenuated cortical response to mechanical loading observed in the present study may reflect impairment of specific mechanotransduction pathways rather than a generalized loss of osteoanabolic capacity.

To investigate the molecular mechanisms potentially underlying this phenotype, we integrated whole ulna and osteoblast transcriptomic datasets and identified *Nr4a2* as a candidate regulator of *Wnt1*-associated mechanotransduction. Mechanical loading activates several signaling pathways, including Piezo-mediated mechanosensing and signaling pathways involving NFAT, YAP1, and β-catenin (34, 35). Within this complex network, *Nr4a2* emerged as a potential transcriptional regulator of osteogenic responses to mechanical stimulation. Notably, the *Wnt1*^G177C^ mutation attenuated mechanically induced *Nr4a2*, *Runx2*, and *Sp7* expression while preserving *Ptgs2* induction. This differential response suggests that the mutation does not abolish cellular mechanosensitivity but preferentially affects transcriptional programs associated with osteoblast differentiation. These findings raise the possibility that dysregulated *Nr4a2* expression contributes to the impaired osteogenic responses observed in *Wnt1*-associated skeletal disorders.

*Nr4a2*, also known as *Nurr1*, is an orphan nuclear receptor implicated in osteoblast differentiation and osteogenic gene regulation. Previous studies have demonstrated its ability to transactivate the osteocalcin promoter and promote osteoblast differentiation (29, 30). Consistent with these observations, our functional experiments demonstrate that *Nr4a2* positively contributes to osteoblast differentiation, as evidenced by reduced cellular Alp activity and *Alpl* expression following its silencing. Interestingly, *Nr4a2* depletion reduced *Alpl* expression without significantly affecting *Runx2*, *Sp7*, or *Col1a1*, suggesting that *Nr4a2* may regulate specific osteogenic processes rather than broadly controlling osteoblast lineage-associated transcription. These observations suggest that *Nr4a2* may contribute to osteoblast differentiation through mechanisms that do not necessarily involve changes in the expression of key osteogenic transcription factors. Together with our previous identification of *Plat* as a *Wnt1*-associated osteogenic mediator (17), these findings suggest that *Wnt1* may influence osteoblast differentiation through multiple downstream regulatory mechanisms.

Canonical Wnt/β-catenin signaling is essential for skeletal development and osteoblast differentiation, although its effects depend on cellular context and differentiation stage (8–10, 31, 36). Our findings support a potential regulatory relationship among *Wnt1*, β-catenin, and *Nr4a2*. Specifically, *Wnt1* or *Ctnnb1* silencing reduced *Nr4a2* expression, whereas *Nr4a2* depletion did not significantly alter the expression of either *Wnt1* or *Ctnnb1*. Moreover, combined knockdown did not further suppress cellular Alp activity compared with individual knockdowns, consistent with potentially overlapping regulatory functions. Notably, *Wnt1* silencing did not alter *Ctnnb1* mRNA expression, which is compatible with the predominantly post-translational regulation of β-catenin activity (36). Our previous observation that *Wnt1* depletion reduces mechanically induced active β-catenin further supports this relationship (17). Collectively, these findings suggest that *Nr4a2* may act downstream of *Wnt1*-associated β-catenin signaling during osteoblast differentiation. However, whether β-catenin directly regulates *Nr4a2* transcription remains unknown, and the absence of an additive effect following combined knockdown is insufficient to establish a linear signaling pathway.

### Limitations

Several limitations should be considered. Although genotype-specific strain calibration achieved comparable target strains, differences in bone geometry and matrix properties may have influenced local strain distributions. Furthermore, the absence of a significant loading-induced increase in cortical thickness in mutant mice does not, by itself, establish a statistically significant genotype-by-loading interaction. Whole ulna RNA-seq also captures transcriptional profiles from multiple cell populations and cannot resolve cell-specific transcriptional responses. Similarly, the integrated transcriptomic analysis identifies candidate regulators but does not establish direct mechanistic relationships. Furthermore, the contribution of *Nr4a2* to skeletal mechanoadaptation remains untested *in vivo*, and the proposed regulatory relationship requires direct mechanistic validation. Future studies combining osteoblast-lineage-specific *Nr4a2* deletion with rescue experiments, β-catenin activity measurements, and chromatin-based analyses will help clarify these relationships and determine whether *Nr4a2* directly contributes to loading-induced bone formation.

In conclusion, our findings demonstrate that the osteogenesis imperfecta-associated *Wnt1*^G177C^ mutation is associated with attenuated cortical adaptation to mechanical loading and impaired mechanically induced osteogenic transcriptional responses. We identify *Nr4a2* as a regulator of osteoblast differentiation and a candidate component of *Wnt1*-associated mechanotransduction. These findings advance our understanding of the molecular mechanisms potentially contributing to *Wnt1*-associated skeletal fragility and provide a foundation for future studies investigating the role of *Nr4a2* in skeletal mechanoadaptation.

## Data availability statement

The RNA sequencing datasets generated and analyzed during this study have been deposited in the NCBI Gene Expression Omnibus (GEO) repository (37) under accession number GSE354402. All other data supporting the findings of this study are available from the corresponding authors upon reasonable request.

## Ethics statement

The animal study was approved by the Regierungspräsidium Tübingen, Germany (license no. 1566). All animal experiments were conducted in accordance with applicable institutional and national guidelines for animal experimentation.

## Authors’ contributions

M.A., A.S. and A.I. conceived and designed the study. M.A., C.K., H.S., M.H.-L., V.F., A.E., and S.N. performed the experiments. M.A. and A.I analyzed the data. M.A., T.A.-Y., M.Am., T.S., and A.I. interpreted the findings. M.A. and A.I. drafted the manuscript. All authors critically reviewed the manuscript and approved the final version.

## Funding

This work was supported by the German Research Foundation (DFG, Project ID 447674765, IG18/21-1) and Collaborative Research Center (CRC) 1149 (DFG, Project ID 251293561, B09 INST 40/682-1).

## Acknowledgements

We gratefully acknowledge the staff of the animal facility at Ulm University for their expert assistance. We also sincerely thank Iris Baum, Bettina Herde, Justyna Pawlak-Wurster, Sandra Richter, Andrea Böhmler, Tina Vogel, and Patrizia Horny for their excellent technical support.

## Conflict of interest

The authors declare that they have no conflict of interest.

## Notes

### Competing Interest Statement

The authors have declared no competing interest.

