## Supplementary File for "Impaired skeletal mechanoadaptation in *Wnt1*^G177C^ mutant mice is associated with altered *Nr4a2* expression"

Title:

Running title:

#### *Wnt1*-associated skeletal mechanoadaptation


Mubashir Ahmad[1,*], Christoph Kölbl[1], Humma Sarwar[1], Melanie Haffner-Luntzer[1], Verena Fischer[1], Amelie Eckert[1], Sandra Nungeß[1], Astrid Schoppa[1], Timur Alexander Yorgan[2], Michael Amling[2], Thorsten Schinke[2], Anita Ignatius[1,*]

[1]Institute of Orthopedic Research and Biomechanics, Ulm University Medical Center, Ulm, Germany.

[2]Department of Osteology and Biomechanics, University Medical Center Hamburg-Eppendorf, Hamburg, Germany.

***Correspondence:**
Anita Ignatius
anita.ignatius@uni-ulm.de

Mubashir Ahmad
ahmad.mubashir@uni-ulm.de

### Supplementary Information

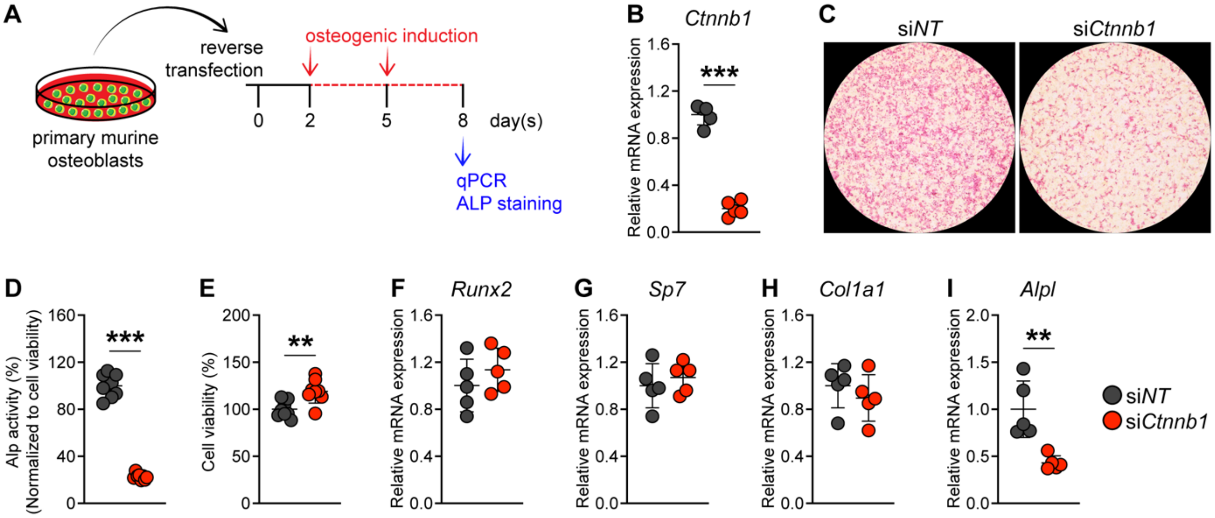


**Supplementary Fig. 1 | *β-Catenin* knockdown impairs osteoblast differentiation.** **(A)** Schematic overview of siRNA-mediated *Ctnnb1* knockdown in primary murine osteoblasts, followed by osteogenic differentiation. Cells were transfected for 2 days and subsequently differentiated for 6 days. **(B)** Quantification of *Ctnnb1* mRNA expression following transfection with si*NT* or si*Ctnnb1* (n=5/group). **(C)** Representative Alp staining of si*NT*- and si*Ctnnb1*-transfected osteoblasts (n=8/group). **(D)** Quantification of cellular Alp activity (n=8/group). **(E)** Assessment of cell viability (n=8/group). **(F-I)** qRT-PCR analysis of the osteogenic markers *Runx2*, *Sp7*, *Col1a1*, and *Alpl*. Data are presented as scatter dot plots with mean and standard deviation. Statistical significance between two groups was determined using an unpaired two-tailed Student’s *t*-test. $**P < 0.01$, and $***P < 0.001$.
